# ACLY deficiency suppresses type I interferon response by upregulating KDM6A and suppressing STING in atherosclerotic plaque macrophages

**DOI:** 10.64898/2026.11.25.769198

**Authors:** Khadeja Tul Kubra, Sathish Babu Vasamsetti, Mohammad Afaz Uddin, Satvik Garg, Partha Dutta

## Abstract

**Background:** Epigenetic and metabolic pathways are increasingly recognized as crucial regulators of atherosclerosis progression. How these pathways control macrophage function within atherosclerotic plaques remains elusive. ATP-citrate lyase (ACLY) serves as a metabolic bridge to chromatin regulation by generating acetyl-CoA. This substrate governs chromatin accessibility and histone-modifying enzyme activity, linking fatty acid synthesis to chromatin-dependent innate immunity. Whether ACLY regulates STING-driven type I interferon signaling in atherosclerosis has not been examined.

**Methods:** We generated myeloid-specific *Acly*-deficient mice on the *Ldlr^-/-^* background and fed the mice with an atherogenic diet. Bone marrow derived macrophages were stimulated with oxidized LDL *in vitro*. ACLY expression was measured in mouse and human carotid plaque macrophages using immunofluorescence, qPCR, and enzymatic activity assays. RNA sequencing of sorted aortic macrophages and pathway enrichment analysis identified KDM6A as a candidate downstream regulator of *Acly* deletion. We used siRNA-mediated silencing (*Acly, Kdm6a, Fasn,* and *Acca*), lipidoid nanoparticle based *in vivo* gene silencing, pharmacological inhibition (BMS-303141, ACC inhibitor), and flow cytometry to assess plaque burden and macrophage inflammatory responses. In addition, we performed ChIP-qPCR to evaluate H3K9me3 deposition at the *Sting* promoter and *Sting* expression was measured in *Acly* and *Kdm6a*-deficient macrophages by qPCR and STING activation (pSTING) by immunofluorescence in *Acly*-deficient plaque macrophages.

**Results:** We demonstrated that ACLY is elevated in aortic plaque macrophages of atherosclerotic mice and in macrophages from human carotid endarterectomy plaques. Myeloid-specific *Acly* deletion reduced plaque burden, necrotic core area, and macrophage accumulation, and suppressed pro-inflammatory cytokine production. RNA sequencing of *Acly*-deficient aortic macrophages revealed coordinated downregulation of type I IFN genes and identified KDM6A as an upstream transcriptional regulator. *Acly* deficiency upregulated KDM6A and increased deposition of the repressive histone mark H3K9me3 at the *Sting* promoter, thereby suppressing STING expression and type I IFN signaling. Macrophage-specific *Kdm6a* silencing reversed *Acly* deficiency-mediated suppression of STING and type I IFN genes, restored H3K9me3 levels, resulting in increased plaque burden and necrotic core area formation.

**Conclusions:** ACLY promotes atherogenesis by suppressing KDM6A-dependent epigenetic repression of STING in plaque macrophages. Defining the ACLY-KDM6A-STING axis *in vivo* could identify a potential therapeutic target to reduce plaque vulnerability.

## Introduction

The lipid-driven chronic inflammatory disease atherosclerosis is the underlying cause of many cardiovascular diseases. This metabolic disorder of the arterial wall is associated with dysregulated lipid and glucose metabolism. Emerging evidence highlights the significance of epigenetics in atherosclerosis as gene expression is regulated by DNA methylation and histone modifications [1, 2]. Differentially methylated DNA motifs have recently been found to be biologically associated with coronary artery disease prevalence in an Epigenome-Wide Association Study (EWAS) [3]. Additionally, increased H3K9 acetylation was observed at the promoter region of matrix metalloproteinases (*Mmps*) [4], an enzyme that contributes to plaque destabilization and rupture [5]. Histone modification-mediated gene reprogramming guides macrophage polarization in response to metabolic and inflammatory cues [6]. However, cellular metabolism-mediated epigenetic modifications controlling macrophage-driven inflammatory response in atherosclerosis are not yet elucidated.

ATP citrate lyase (ACLY), a rate limiting enzyme in the fatty acid synthesis pathway, promotes histone acetylation [7–9], connecting cellular metabolism and epigenetic regulation. This homotetrameric enzyme catalyzes the production of acetyl-CoA, which serves as a donor for lysine acetyltransferase in histone acetylation, mediating *de novo* lipogenesis [10]. The metabolism of acetyl-CoA is regulated spatially and temporally to evoke responses to signaling cues and nutrient availability [11]. LPS-induced metabolic alterations in macrophages promote ACLY activation, which in turn regulates cytokine expression (*Il6, Il12b)* [12–15]. Additionally, ACLY-driven lipogenesis is essential for the growth, survival, and proliferation of cancer cells and activated fibroblasts in the liver, heart, kidney, lung, and colon [16–21]. In this context, ACLY has gained attention as a compelling target to treat cancer, steatohepatitis, and hypercholesterolemia [22]. Congruently, ACLY inhibition offers a treatment approach for atherosclerosis by lowering hepatic lipogenesis and by promoting plaque stability [23, 24].

Although the evidence of ACLY’s role in inflammation is emerging, how this metabolic enzyme drives inflammation is not understood. Atherosclerosis triggers pro-inflammatory cytokine production by inducing the release of oxidized mitochondrial DNA (mtDNA), which is recognized by the Stimulator of Interferon Genes (STING) [25, 26]. Liver X receptor-associated lipid metabolism has recently been shown to modulates STING-mediated innate immunity [27]. The metabolic and epigenetic pathways regulating STING expression and ensuing inflammation in plaque macrophages have not been characterized.

The main goal of this study is to understand how metabolic-epigenetic rewiring in atherosclerotic plaque macrophages promotes inflammation and atherogenesis. Using samples from mice and patients with atherosclerosis, we observed that plaque macrophages expressed high level of ACLY. Macrophage-specific *Acly* deficiency alleviated atherosclerosis by reducing the type I interferon response. Macrophage ACLY boosted the type I interferon response by augmenting STING expression. Mechanistically, ACLY suppressed lysine-specific demethylase 6A (KDM6A), which diminished the heterochromatin mark H3K9me3 at the STING promoter, reducing the expression of this gene. Congruently, macrophage-specific silencing of *Kdm6a* abolished atheroprotection and suppressed inflammation due to macrophage *Acly* deficiency. Beyond its established canonical role in lipid metabolism, we discovered that ACLY controls STING-driven innate immunity in atherosclerotic plaque macrophages. Targeting the ACLY-KDM6A-STING axis presents a potential therapeutic approach to reduce macrophage-driven inflammation in atherosclerosis.

## Results

### ACLY levels increase in macrophages during atherosclerosis

To determine the expression of ACLY in macrophages under pro-atherogenic conditions, we exposed bone marrow–derived macrophages (BMDMs) to native LDL (nLDL) or oxidized LDL (oxLDL). ACLY transcription (Figure 1A) and protein abundance (Figure 1B) were significantly upregulated after oxLDL exposure, and cytokine production increased in a time-dependent manner (Supplementary Figure 1A-1B). To further delineate the role of ACLY expression *in vivo, ApoE^−/−^* mice were fed with a high-fat diet (HFD) or a regular diet for 4 months. *Acly* mRNA expression was significantly higher in aortic macrophages of HFD-fed *ApoE^−/−^* mice (Figure 1C). Furthermore, we stained aortic root sections with antibodies against ACLY and observed that both the number and mean fluorescence intensity of ACLY-expressing macrophages were significantly higher in atherosclerotic plaque macrophages of HFD-fed mice (Figure 1D). Consistently, ACLY enzymatic activity was significantly higher in oxLDL-stimulated macrophages (Figure 1E). We also observed increased ACLY expression in atherosclerotic macrophages in patients (Figure 1F, Supplementary Figure 1G, patient characteristics in Supplementary Table 3).

**Figure 1:**
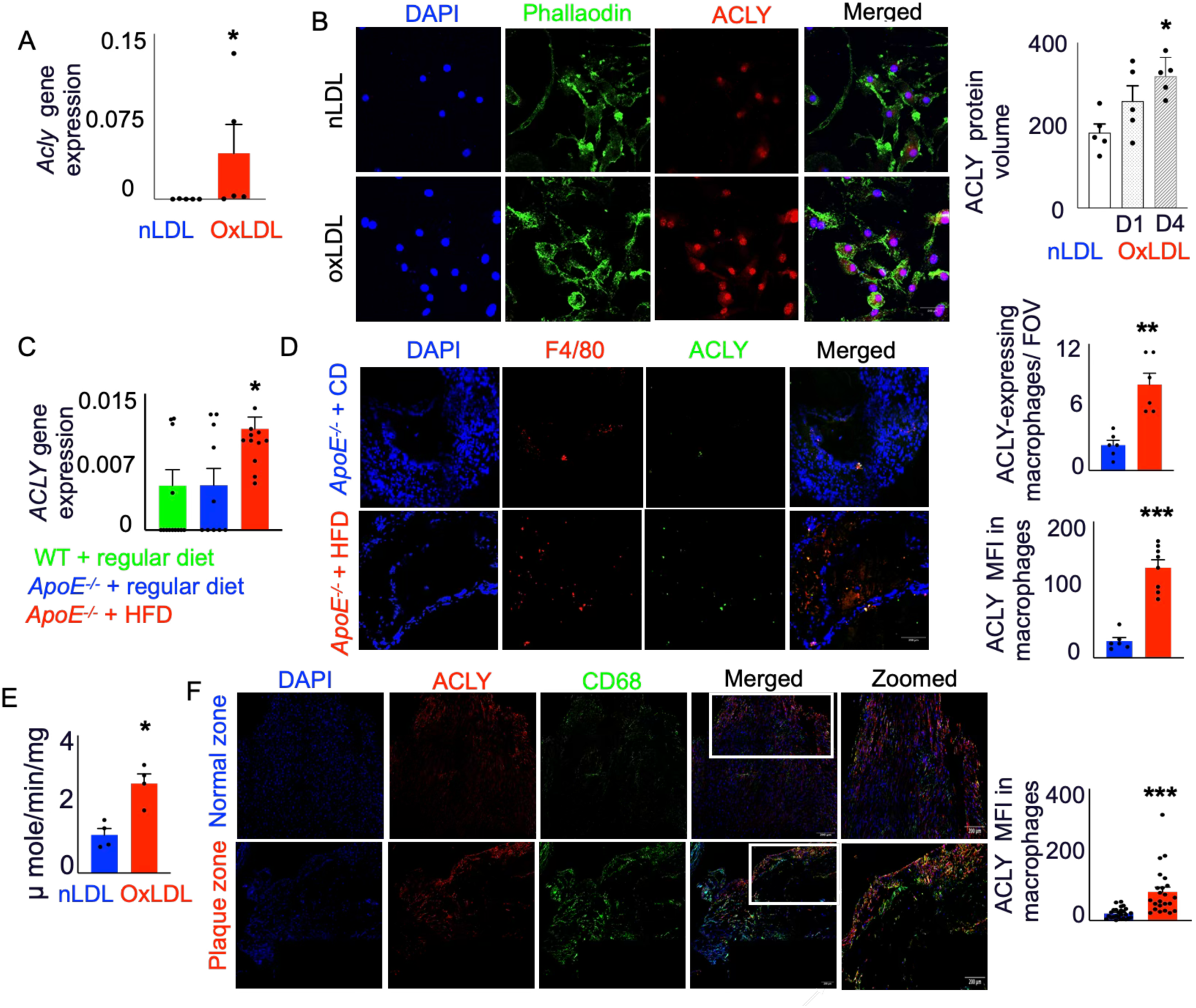
ACLY levels increase in macrophages in atherosclerosis. (A) *Acly* gene expression in BMDMs treated with nLDL or oxLDL was measured by qPCR. (n=5/group, Mann-Whitney test) (B) Representative immunofluorescence images of BMDMs stimulated with nLDL or oxLDL and stained with phalloidin (cytoskeleton) and ACLY are shown. Quantification of ACLY at days 1, 2, and 4 is provided (right) (n=5, one-way ANOVA with Bonferroni post hoc test). (C) *ACLY* gene expression in aortic root macrophages isolated from wild-type (WT) mice on a regular diet, ApoE^⁻/⁻^ mice on regular diet, and ApoE^⁻/⁻^ mice on a high-fat diet (HFD) was measured by qPCR. (n=10-13, one-way ANOVA with Bonferroni post hoc test). (D) Representative immunofluorescence images showing F4/80 and ACLY expression in aortic root sections from *ApoE*^⁻/⁻^ mice fed with a regular diet or HFD. ACLY-expressing macrophages per aortic root and ACLY mean fluorescence intensities in macrophages are quantified. (n=6-8, Mann-Whitney test). (E) ACLY enzymatic activity in macrophages stimulated with either nLDL or oxLDL is measured. (n=4, Mann-Whitney test). (F) Representative confocal images of human carotid endarterectomy sections from normal and plaque zones, stained for DAPI (blue), CD68 (red), and ACLY (green), with merged and magnified (inset) images are shown. ACLY mean fluorescence intensity (MFI) in CD68+ macrophages is quantified (right). n=6, Mann-Whitney test Data represent mean ± SEM. *p<0.05, **p<0.01, ***p<0.001.

### ACLY regulates inflammation in macrophages

To understand whether ACLY directly modulates macrophage inflammatory activity, we treated BMDMs with an ACLY inhibitor (BMS-303141) after oxLDL exposure. ACLY inhibition resulted in significantly lower production of IL-1β, IL-6, TNF-α, and MCP-1 (Figure 2A) without altering macrophage viability (supplementary figure 1C). To further confirm the role of ACLY on inflammation, we silenced *Acly* in oxLDL-treated BMDMs using small interference RNA (siRNA) (supplementary figure 1D). Pro-inflammatory cytokines, chemokines, and MMPs were significantly reduced at the transcript level after si*Acly* treatment (Figure 2B). Furthermore, the coordinated transcriptional repression was accompanied by the reduction of pro-inflammatory cytokine release (IL-1β, IL-6, and TNF-α) (Figure 2C). These results suggest that ACLY is crucial for macrophage-associated inflammation. To examine whether the suppressed inflammatory cytokine production is due to reduced fatty acid synthesis, we silenced two major downstream enzymes of the fatty acid synthesis pathway - acetyl-CoA carboxylase alpha (ACCA) (supplementary figure 1E) and fatty acid synthase (FASN) (supplementary figure 1F). Interestingly, neither *Fasn* (Figure 2D) nor *Acca* (Figure 2E) silencing was able to suppress inflammatory cytokine production. Similarly, although an ACC inhibitor did not alter most inflammatory gene expression, it significantly reduced *Il1b* and *Nlrp3* expression (Figure 2F). These data indicate that the decreased inflammatory response is unique to *Acly* suppression rather than a general outcome of limiting lipid synthesis.

**Figure 2:**
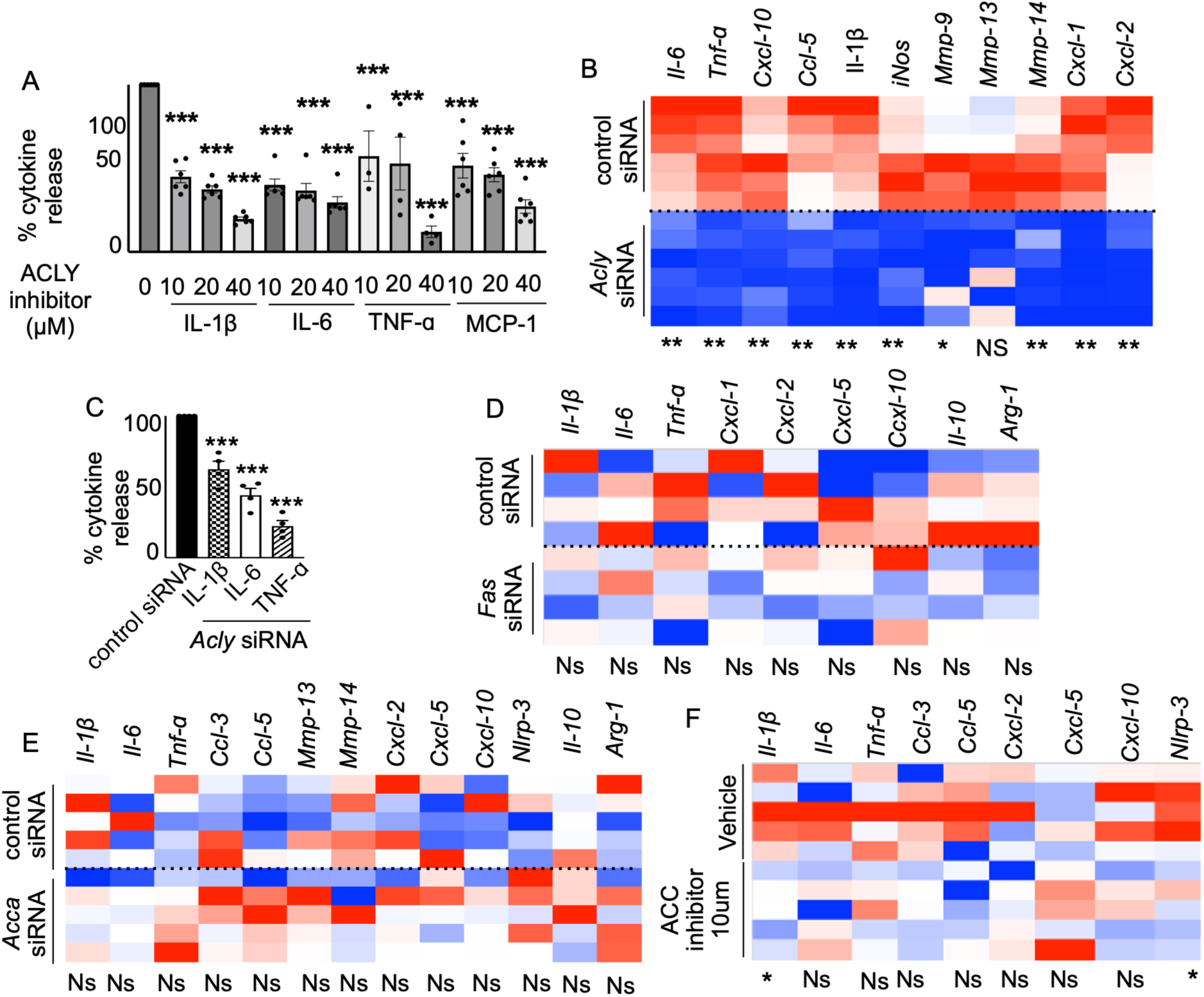
ACLY augments inflammation in macrophages. (A) Cytokine release (IL-1β, IL-6, TNF-α, and MCP-1) from oxLDL-stimulated macrophages treated with increasing concentrations of an ACLY inhibitor (0, 10, 20, 40 µM) is measured by ELISA. The data are expressed as percentage of vehicle control. (n=3-6, one-way ANOVA with Bonferroni post hoc test). (B) Inflammatory gene expression in oxLDL-stimulated macrophages transfected with either control or *Acly* siRNA is measured by qPCR. (n = 6, Mann-Whitney test). (C) Cytokine release (IL-1β, IL-6, TNF-α) from oxLDL-stimulated macrophages transfected with control siRNA or *Acly* siRNA is measured by ELISA. The data are expressed as percentage of control siRNA. (n=4, one-way ANOVA with Bonferroni post hoc test). (D-F) Inflammatory gene expression in macrophages is measured by qPCR after *Fasn* (D) and *Acca* (E) silencing, and ACC inhibition (F). (n=4-6, Mann-Whitney test). Data represent mean ± SEM. Statistical significance indicated as Ns (not significant), *p<0.05, **p<0.01, ***p<0.001.

### Effect of myeloid-specific *Acly* on HFD-induced atherosclerosis

To determine whether myeloid *Acly* contributes to atherosclerotic plaque development, we generated bone marrow chimeric mice by transplanting *LysM^Cre/+^Acly^fl/fl^* and *LysM*^+/+^*Acly*^fl/fl^ bone marrow cells in *Ldlr^-^*^/-^ mice and fed them with an atherogenic diet for four months. *LysM^Cre/+^Acly^fl/fl^* mice had a lower atherosclerotic burden, as shown by decreased plaque areas compared to *LysM*^+/+^*Acly*^fl/fl^ littermate control mice, indicating attenuated lesion development (Figure 3A), which is in line with the previous report [23]. The necrotic core area, which is a crucial indicator of plaque instability, was significantly reduced, suggesting that loss of *Acly* in myeloid cells restricts plaque growth and supports a more stable plaque phenotype. To validate our findings, we also measured plaque root ratio by Oil Red O staining and observed similar results (Figure 3B). Macrophages are crucial for the integration of metabolic and inflammatory signals in atherosclerotic plaques [28, 29]. These cells mediate plaque progression by regulating lipid uptake, efferocytosis, and the secretion of inflammatory cytokines. To probe the role of ACLY in macrophage abundance, we performed flow cytometry on enzymatically digested aortas to examine the immune cell dynamics associated with attenuated plaque burden. Deletion of myeloid *Acly* significantly reduced the number of myeloid cells and macrophages (Figure 3C), suggesting a supportive role of ACLY in plaque progression.

**Figure 3:**
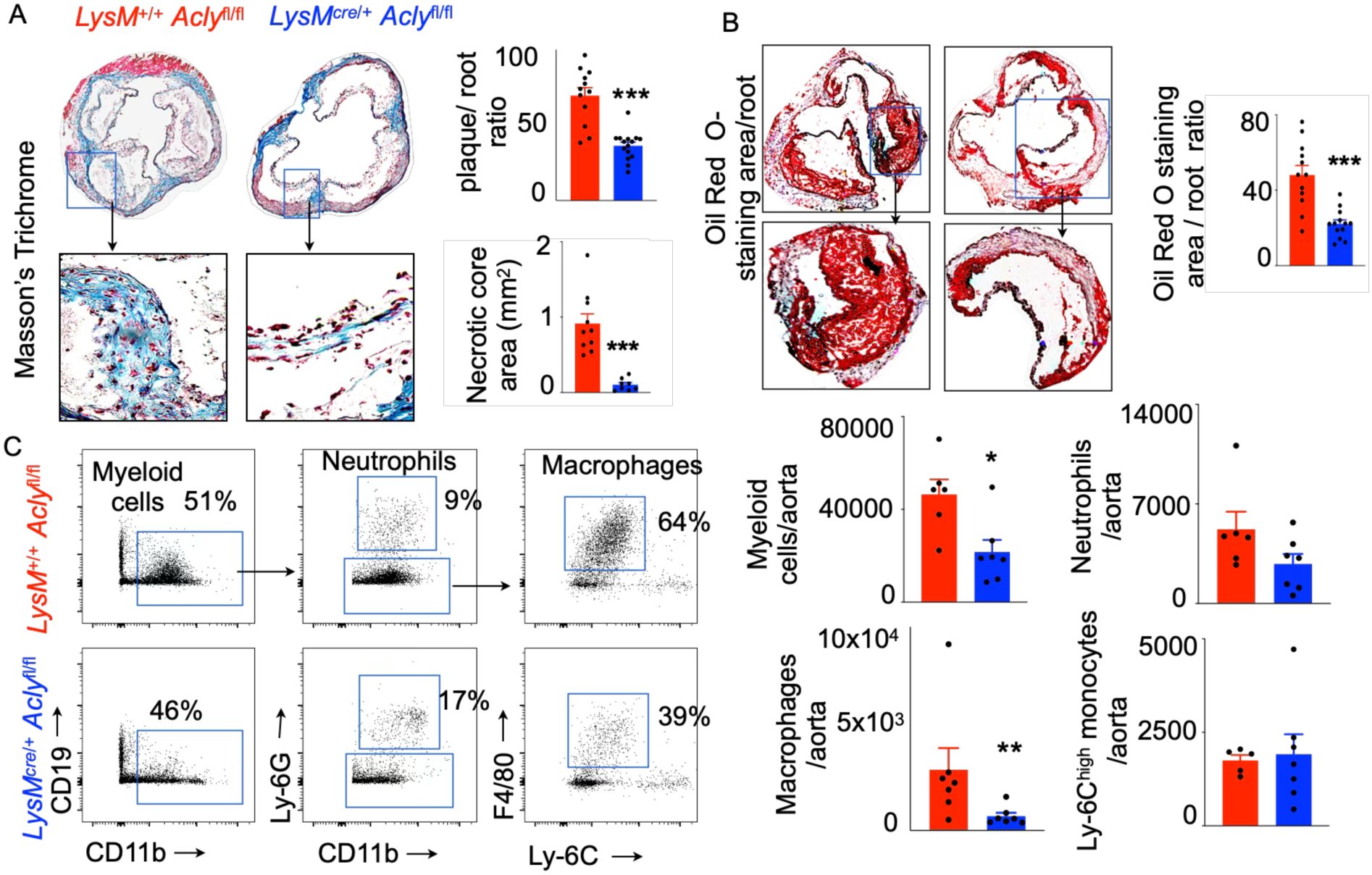
ACLY deletion attenuates atherosclerosis. (A) Representative Masson’s Trichrome images of aortic root sections from *LysM*^+/+^*Acly*^fl/fl^ and *LysM^Cre/+^Acly^fl/fl^* mice fed with a high-fat diet are provided. Higher magnification images of atherosclerotic plaques are shown below. Quantification of plaque/root ratio (top right, n=12-16/group, Mann-Whitney test) and necrotic core area (mm²) (bottom right, n=6-8/group, Mann-Whitney test) is shown. (B) Representative images of oil Red O-stained aortic root sections from *LysM*^+/+^*Acly*^fl/fl^ and *LysM^Cre/+^Acly^fl/fl^* mice fed with a high-fat diet are included. The quantification of oil Red O staining as area/root ratio is provided. (n=12, Mann-Whitney test). (C) Flow cytometry plots and quantification of myeloid cells, macrophages, neutrophils, and Ly-6C^high^ monocytes per aorta are shown. n = 5-7, Mann-Whitney test. Data represent mean ± SEM. *p<0.05, **p<0.01, ***p<0.001.

### RNA-seq analysis of *Acly*-deficient aortic macrophages

To investigate the molecular mechanisms and transcriptional consequences of macrophage-specific *Acly* deletion, we performed RNA-seq on sorted aortic macrophages isolated from the *LysM*^+/+^*Acly*^fl/fl^ and *LysM^Cre/+^Acly^fl/fl^* bone-marrow chimeric *Ldlr^-/-^* mice (Figure 4A). Differential expression analysis revealed downregulation of *Ifn-α1, Ifn-α14, Ifn-α5 Ifit3, Isg15,* and *Cxcl10*, which are type I IFN-responsive genes, in *Acly*^-/-^ plaque macrophages (Figure 4B). Furthermore, the KDM6A downstream target genes *Alb, Gc, Ttr,* and *Pah* were upregulated in absence of myeloid *Acly* (Supplementary Table 1 and Figures 4B and 4C). Ingenuity Pathway Analysis (IPA) identified upregulation of 10 prominent pathways, including cholesterol secretion and broader lipid metabolic processes, in aortic macrophages isolated from *Acly*-deficient mice (Figure 4D). Moreover, several predicted transcriptional drivers of these pathways were identified. Among these transcriptional drivers, KDM6A, which is a histone demethylase, demonstrated a positive Z-score, signifying the activation of a regulatory network controlled by KDM6A in absence of myeloid *Acly* (Figure 4E). Based on these results, we hypothesize that KDM6A-dependent epigenetic alterations mediate atheroprotection in absence of myeloid *Acly*.

**Figure 4:**
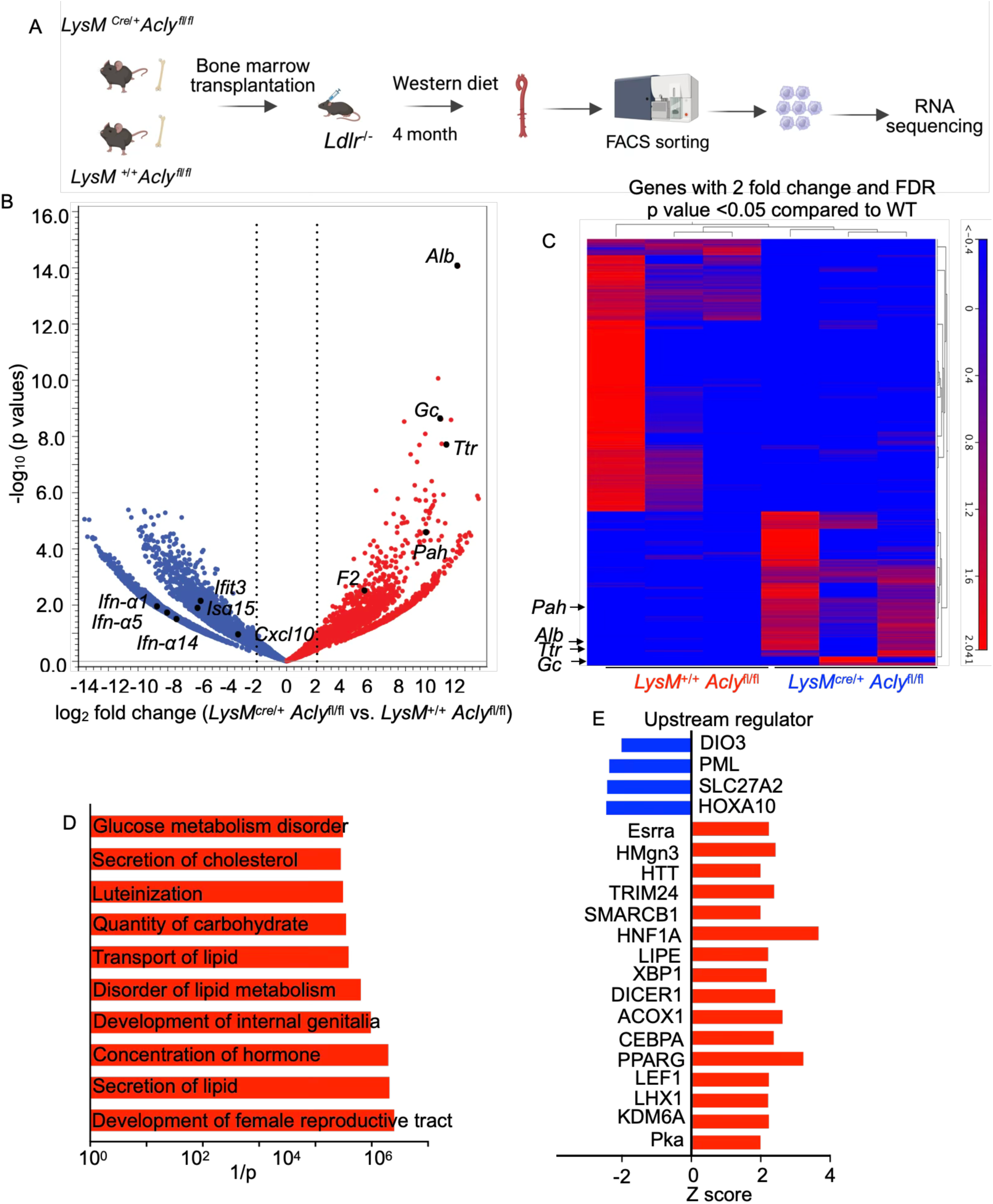
RNA sequencing of aortic macrophages from myeloid-specific *Acly*-deficient mice reveals KDM6A as an upstream regulator. (A) Experimental schematic: Bone marrow from *LysM*^+/+^ *Acly*^fl/fl^ and *LysM^Cre/+^Acly^fl/fl^* mice was transplanted into irradiated *Ldlr*^⁻/⁻^ recipients mice fed with an HFD. After 4 months, aortic macrophages were sorted and subjected to RNA sequencing. (B) The volcano plot shows differentially expressed genes in *LysM*^+/+^ *Acly*^fl/fl^ and *LysM^Cre/+^Acly^fl/fl^* aortic macrophages (log₂ fold change on x-axis, −log₁₀ p-value on y-axis). Significantly altered interferon-stimulated genes (*Ifn-α1*, *Ifn-α5*, *Ifn-α14*, *Ifit3*, *Isg15*, *Cxcl10, Alb*, *Gc*, *Ttr*, *Pah*, and *F2*) are labelled. The dotted lines indicate ±2-fold change thresholds. (C) The heatmap shows the genes with ≥2-fold change and FDR-adjusted p<0.05 comparing *LysM*^+/+^ *Acly*^fl/fl^ and *LysM^Cre/+^Acly^fl/fl^* aortic macrophages. (D) Ingenuity Pathway Analysis (IPA) of top enriched biological processes/diseases in aortic macrophages from *Acly*-deficient mice. (E) IPA upstream regulator analysis of differentially expressed genes revealed predicted activated (red, positive Z score) and inhibited (blue, negative Z score) upstream regulators, including KDM6A, in *LysM^Cre/+^Acly^fl/fl^* aortic macrophages. n=3/group.

### ACLY controls type I IFNs via KDM6A

We observed that type I interferon genes, such as *Ifna1, Ifna5, Ifna14, Ifit3*, and *Isg15* were significantly downregulated in *LysM^Cre/+^Acly^fl/fl^* aortic macrophages (Figure 4B), and KDM6A emerged as an upstream regulator of these transcriptional alterations. We confirmed the reduction of type 1 IFN genes in *Acly*-deficient BMDMs (Figure 5A). In line with the enrichment of the KDM6A-dependent genes, *Acly*^-/-^ atherosclerotic plaque macrophages expressed higher levels of KDM6A at the protein level (Figure 5B, supplementary figure 2A). To determine whether macrophage type I IFN production is regulated by KDM6A, we silenced the demethylase in *Acly*^-/-^ BMDMs, which reversed *Acly* deficiency-mediated suppression of type I IFN genes (Figure 5C). To elucidate the underlying molecular mechanisms, bone marrow chimeric mice were generated by transplanting *LysM^+/+^Acly^fl/fl^* or *LysM^Cre/+^Acly^fl/fl^* bone marrow cells into *Ldlr^-^*^/-^ mice and fed them with an atherogenic diet for four months. We silenced *Kdm6a* in macrophages in these mice using siRNA incorporated in lipidoid nanoparticles. We validated the efficiency of *Kdm6a* silencing in aortic macrophages (Figure 5D, Supplementary figure 2B). Flow cytometry confirmed that *Kdm6a* silencing in myeloid *Acly*-deficient mice abolished the myeloid *Acly* deficiency-mediated decreases in myeloid cell and macrophage abundance in the aorta as well as neutrophil numbers in the bone marrow (Figure 5E). Moreover, we observed a significant progression of atherosclerotic burden after *Kdm6a* silencing as shown by the increased plaque/root ratio and necrotic core areas (Figure 5F). Consistent with our earlier findings, *Acly* deficiency markedly reduced type I IFN gene expression (Figure 5G). However, *Kdm6a* silencing reversed the suppression of these genes in atherosclerotic plaque macrophages of the bone marrow chimeric mice.

**Figure 5:**
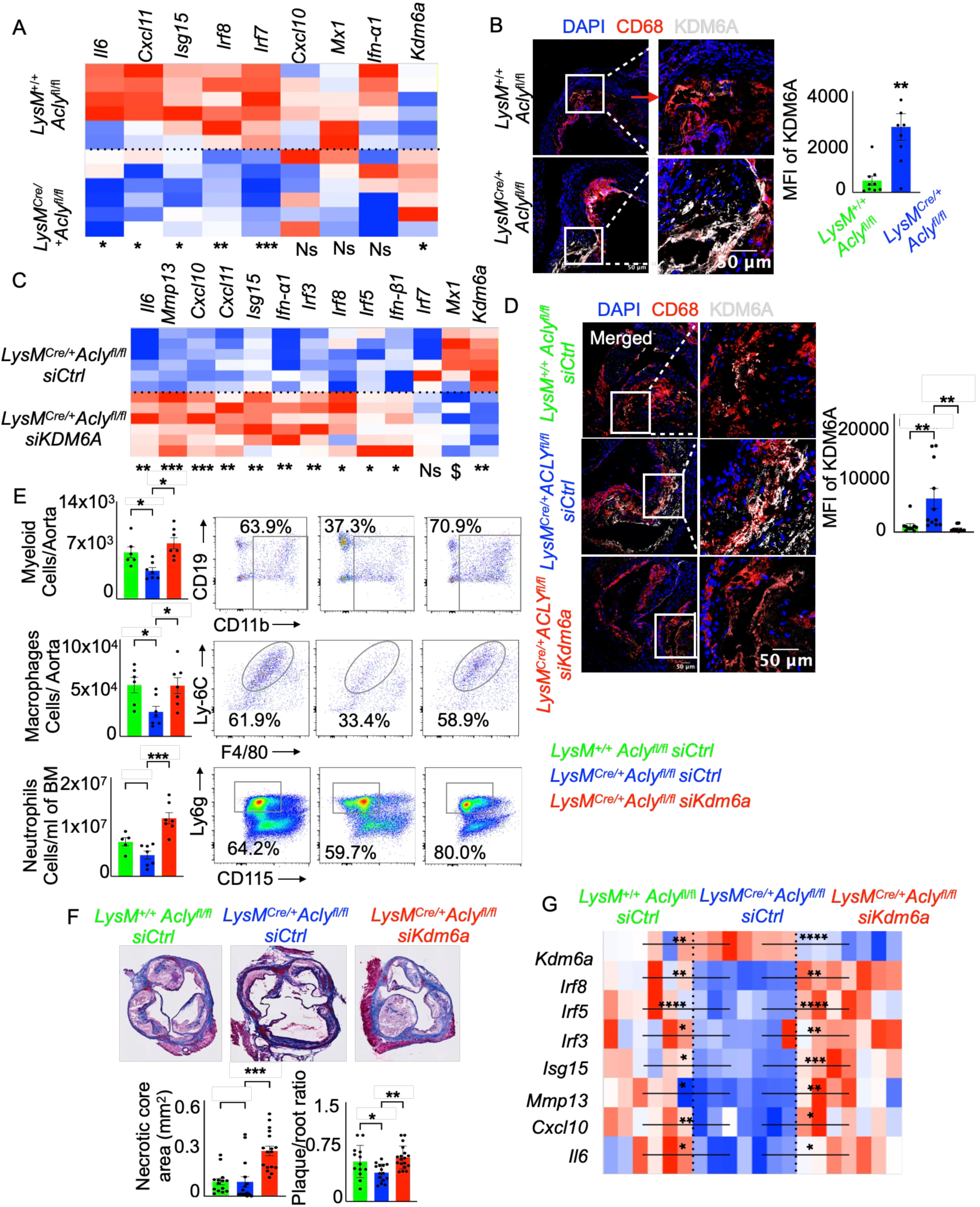
ACLY incites type I IFN response by suppressing KDM6A. (A) The heatmap depicts type I IFN-related gene expression in BMDMs from *LysM*^+/+^ *Acly*^fl/fl^ and *LysM^Cre/+^Acly^fl/fl^* mice. (n=6, Mann-Whitney test). (B) Immunofluorescence microscopy images of aortic root sections stained with KDM6A are provided. Mean fluorescent intensities (MFI) of KDM6A in *LysM*^+/+^ *Acly*^fl/fl^ and *LysM^Cre/+^Acly^fl/fl^* are measured. (C) The heatmap displays inflammatory and type I IFN-related gene expression in *LysM^Cre/+^Acly^fl/fl^* BMDMs treated with either siControl or *siKdm6a*. (n=6, Mann-Whitney test). (D) Confocal microscopy was performed to assess KDM6A MFI in plaque macrophages. (E) Bone marrow from *LysM*^+/+^ *Acly*^fl/fl^ and *LysM^Cre/+^Acly^fl/fl^* mice were transplanted into irradiated *Ldlr*^⁻/⁻^ recipient mice. The mice were treated with either siControl or *siKdm6a* formulated in DOTAP nanoparticles for 8 weeks. Representative flow cytometry plots and quantification of various myeloid cells in the aorta and bone marrow are provided.(F) Masson’s Trichrome-stained aortic root sections were used to evaluate necrotic core area and plaque/root ratio. (G) The heatmap reveals type I IFN-related gene expression in aortic macrophages from the bone marrow transplanted mice treated with either control or Kdm6a siRNA. (n=6-7, one-way ANOVA with Bonferroni post hoc test). Data are mean ± SEM. *p<0.05, **p<0.01, ***p<0.001, NS not significant.

### ACLY regulates STING to produce type I IFNs via KDM6A-mediated H3K9me3

Atherosclerosis accelerates mtDNA synthesis, oxidation, and fragmentation in plaque macrophages. Fragmented mtDNA can exit mitochondria and is sensed by the cGAS-STING signaling pathway [25]. cGAS-STING signaling is the main source of type I IFN response. As such, we next examined whether *Acly*-associated inflammatory type I IFNs signaling is controlled by STING. Our findings identified that *Acly* deficiency markedly reduced the mRNA level of *Sting* in BMDMs (Figure 6A). Moreover, immunofluorescence analysis revealed reduced pSTING expression in *Acly*-deficient plaque macrophages (Figure 6B). Since KDM6A is a chromatin-modifier, to confirm the impact of macrophage *Acly* on histone modification, we assessed H3K9me3, a repressive histone mark. *Acly* deficiency enriched H3K9me3 expression in aortic macrophages (Figure 6C). Immunoblot analysis confirmed this finding, demonstrating elevated H3K9me3 protein abundance in BMDMs lacking *Acly* (Figure 6D). To directly explore the mechanistic link between STING-associated chromatin remodeling and KDM6A activity, we investigated whether *Acly* deficiency increases H3K9me3 deposition at the promoter region of *Sting*. Chromatin immunoprecipitation followed by quantitative PCR (ChIP-qPCR) analysis revealed that *Acly*-deficient BMDMs exhibited enhanced H3K9me3 deposition at the *Sting* promoter, and *Kdm6a* silencing reversed this effect (Figure 6E). Finally, to understand the significance of macrophage KDM6A in *Sting* expression, we silenced this epigenetic modifier specifically in macrophages using the lipidoid nanoparticle technology. Macrophage-specific *Kdm6a* silencing abolished STING suppression in absence of *Acly* (Figure 6F and 6G). In line with this finding, *Acly*^-/-^ aortic macrophages of mice treated with si*Kdm6a* displayed lower H3K9me3 expression (Figure 6H, Supplementary figure 2C). Altogether, these results convey that ACLY promotes macrophage STING activation via restricting KDM6A-dependent repressive histone mark H3K9me3. This results in a type I IFN response and atherosclerosis aggravation (Figure 6I).

**Figure 6:**
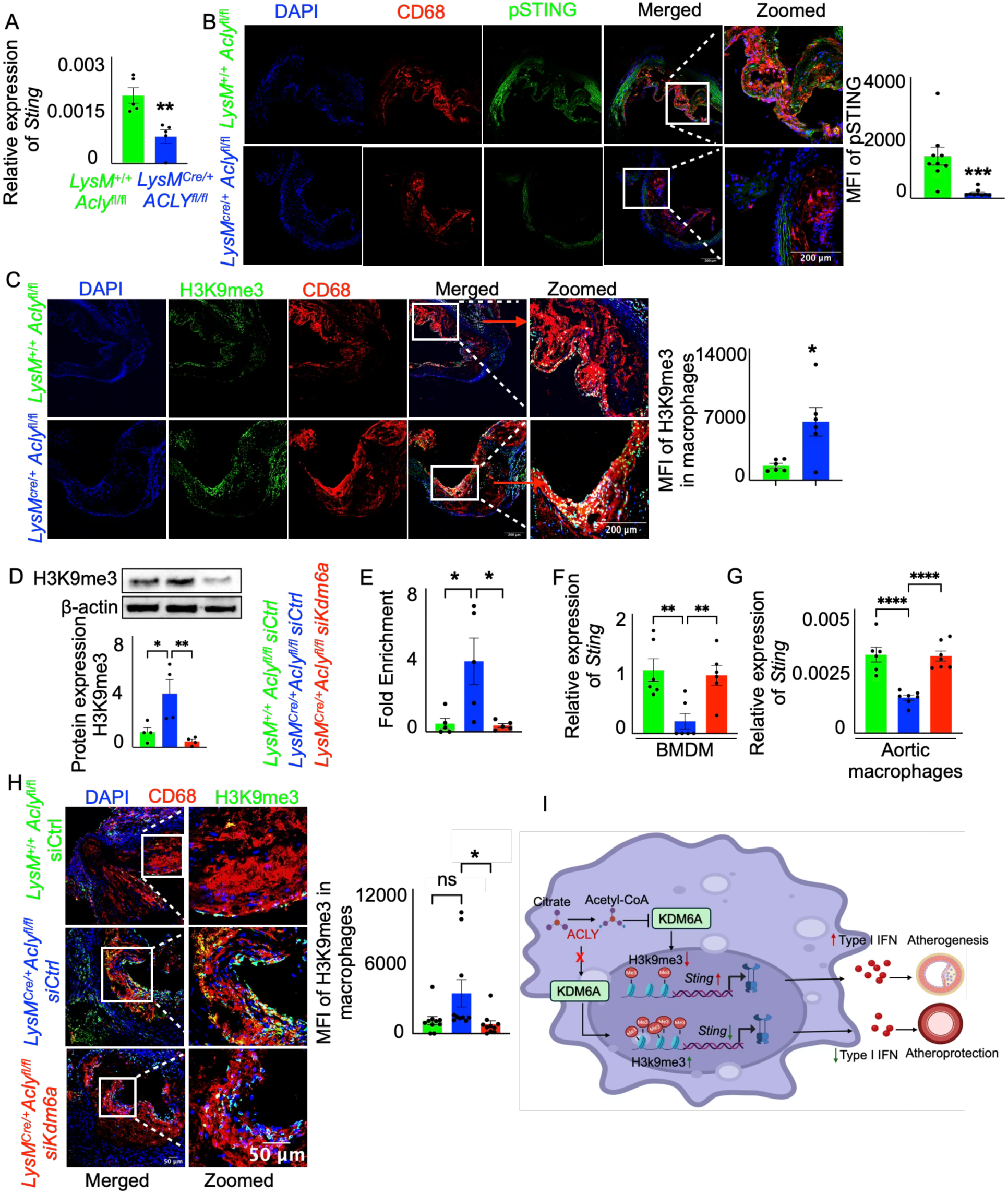
ACLY promotes STING expression by suppressing KDM6A-mediated H3K9me3. (A) Relative *Sting* expression in BMDMs from *LysM*^+/+^ *Acly*^fl/fl^ and *LysM^Cre/+^Acly^fl/fl^* mice was measured by qPCR. (n=5, Mann-Whitney test). (B) Representative immunofluorescence images showing CD68 and pSTING in aortic root sections from *LysM*^+/+^ *Acly*^fl/fl^ and *LysM^Cre/+^Acly^fl/fl^* mice are shown. The MFI of p-STING is measured. (n=9, Mann-Whitney test). (C) Confocal microscopy in aortic root sections was performed to assess H3K9me3 expression in macrophages. MFI of H3K9me3 in plaque macrophages of *LysM*^+/+^ *Acly*^fl/fl^ and *LysM^Cre/+^Acly^fl/fl^* mice were measured. (n=6, Mann-Whitney test). (D) Immunoblot images were used to quantify H3K9me3 in BMDMs obtained from *LysM*^+/+^ *Acly*^fl/fl^ and *LysM^Cre/+^Acly^fl/fl^* mice. (n=4, one-way ANOVA with Bonferroni post hoc test). (E) ChIP-qPCR was performed to assess H3K9me3 deposition at the *Sting* promoter in BMDMs of *LysM*^+/+^ *Acly*^fl/fl^ and *LysM^Cre/+^Acly^fl/fl^* mice treated with either si*Control* or *siKdm6a*. (n=5, one-way ANOVA with Bonferroni post hoc test). Relative *Sting* mRNA expression was measured by qPCR in BMDMs (F) and in sorted aortic macrophages from bone marrow-transplanted chimeric mice (G), using the same experimental groups mentioned before (n=6-7, one-way ANOVA with Bonferroni post hoc test). (H) Confocal microscopy in aortic root sections was performed to assess H3K9me3 expression in macrophages. MFI of H3K9me3 in plaque macrophages of *LysM*^+/+^ *Acly*^fl/fl^ and *LysM^Cre/+^Acly^fl/fl^* mice treated with either siControl or *siKdm6a* were measured. (n=10, one-way ANOVA with Bonferroni post hoc test). (I) Schematic model depicting the ACLY-KDM6A-STING axis in plaque macrophages. Data represent mean ± SEM. *p<0.05, **p<0.01, ***p<0.001.

## Discussion

Atherosclerosis is increasingly recognized as an immunometabolic disorder in which cellular metabolism dictates inflammatory fate. Fatty acids have emerged as active regulators of this process modulating immune cell responses to inflammatory cues [30, 31]. However, whether metabolic enzymes exert decisive control over macrophage innate immunity remains largely unexplored. In the present study, we uncover a previously unrecognized epigenetic-metabolic axis where ACLY governs macrophage innate immune responses via the STING pathway.

Our *in vivo* findings suggest that *Acly* deficiency suppresses IFN-I response and limits atherosclerosis. However, disruption of KDM6A by ACLY counteracts these effects by restoring IFN-I signaling and exacerbating plaque burden and necrotic core formation. These results identify the ACLY-KDM6A axis as a crucial modulator of STING-dependent innate immunity driven by IFN-I in atherosclerosis.

A major insight of our study is the suppression of IFN-I signaling in *Acly*-deficient macrophages. Type I IFNs promote lipid uptake in monocytes and macrophages by upregulating scavenger receptor class A, accelerating foam cell formation [32]. This pathway is also associated with chemokine-dependent leukocyte recruitment into atherosclerotic lesions. Myeloid-specific inhibition of type 1 IFNs has been shown to reduce cellular recruitment to lesions, thereby ameliorating atherosclerosis [33]. Recent evidence suggests that STING-driven type I IFN signaling regulates leukocyte-endothelial transmigration and monocyte reprogramming [34, 35]. Moreover, STING regulates metabolic homeostasis by controlling polyunsaturated fatty acid (PUFA) desaturation [36], orchestrating bidirectional coupling between lipid metabolism and STING-dependent immunity. Collectively, this evidence positions STING as a mediator between IFN-I-driven innate immunity and lipid metabolism, consistent with our transcriptomic finding that *Acly* deficiency downregulates type I IFN genes in plaque macrophages.

The STING-cGAS pathway has been shown to induce the type I IFN response in various diseases [37–47] and also mediates lysosomal biogenesis and autophagy independent of canonical DNA sensing [48, 49]. Cytoplasmic DNA, including mitochondrial DNA (mtDNA) and double-stranded DNA (dsDNA), activates this pathway that triggers inflammatory responses, which in turn promote plaque development and neurological dysfunction [50, 51]. Under pathological conditions, mtDNA is released into the cytoplasm. It is recognized by cGAS and activates the STING pathway, which in turn promotes the production of inflammatory cytokines [51]. This mtDNA-cGAS-STING axis is also associated with myocarditis, myocardial infarction, and diabetic cardiomyopathy [52–58]. Moreover, we recently reported that VCAM-1-induced increased mtDNA synthesis in atherosclerotic plaque macrophages activates cGAS-STING [25]. In the present study, we report that ACLY regulates STING expression through epigenetic modifications. This pathway acts as a crucial immune sentinel that triggers type I IFNs in response to cytosolic DNA [59]. Although STING-mediated IFN-I response is well known, the epigenetic regulation of STING via a metabolic enzyme, such as ACLY, has not been investigated.

In atherosclerotic plaques, the pathologic microenvironment exerted by excess lipids, oxidative stress, hypoxia, and chronic inflammation causes persistent activation, metabolic rewiring, and chromatin remodeling of these cells, distinguishing them from circulating or tissue-resident macrophages [60]. Elucidating intrinsic metabolic and epigenetic checkpoints in the plaque microenvironment is crucial for attenuating chronic vascular inflammation and promoting plaque stability. ACLY is an essential mediator of macrophage metabolism and immune function. Our findings expand its function to encompass the epigenetic repression of innate immune signaling pathways. Specifically, we demonstrate that myeloid-specific deletion of *Acly* reduces STING activation by increasing the deposition of the repressive histone mark H3K9me3 at the *Sting* locus, an effect that is mediated by KDM6A.

Thus, H3K9me3 and KDM6A emerge as central nodes in the ACLY-STING axis. H3K9me3 functions as a key epigenetic modifier to regulate inflammatory gene expression and maintain cellular homeostasis. Deletion of the H3K9me3 catalyzer SETDB2 (histone methyltransferase) promotes vascular inflammation and impairs efferocytosis [61, 62]. Despite its known role in gene programming, the metabolic factors that control its deposition and removal in plaque macrophages are largely unknown.

Additionally, the chromatin-modifying enzyme KDM6A has a sex-specific role in epigenetic regulation of cardiac gene expression and frequently mutated in heart failure patients [63]. The loss of KDM6A in hematopoietic cells impairs cardiac recovery by epigenetically reprogramming myeloid cells [63]. The mutation of *Kdm6a* is associated with genetic disorders, resulting in congenital heart defects and severe peripheral vascular disease [64]. This X-linked histone demethylase (KDM6A) is crucial for cardiac development, and its loss can increase oxidative stress [65], which in turn promotes atherosclerosis [66, 67]. KDM6A has also recently been shown to regulate hepatic cholesterol metabolism, independent of its canonical H3K27me3 demethylase activity [68] indicating that KDM6A can act through non-canonical, tissue-specific mechanisms beyond its established demethylase function.

This chromatin-modifying enzyme KDM6A has been primarily studied in development and cancer. It functions as a tumor suppressor in T-cell acute lymphoblastic leukemia [69]. However, the contribution of KDM6A to macrophage innate immune signaling remains poorly understood. We observed that myeloid-specific deletion of *Acly* leads to upregulation of KDM6A, which in turn promotes the accumulation of H3K9me3 at the STING locus. Our data are consistent with published reports that lower levels of H3K9me3 are associated with enhanced histone H3K27 acetylation and disease pathogenesis such as maladaptive fibrosis [70]. Our study identifies KDM6A as a chromatin-based repressor of STING in macrophages, a previously undefined mechanism of STING regulation and suggests macrophage ACLY as a therapeutic target in atherosclerosis. However, this study does not explain the mechanistic link between ACLY and KDM6A transcription. Future studies will investigate whether KDM6A directly recruits an H3K9 methyltransferase such as SETDB1/2.

The therapeutic benefits of ACLY inhibition have been examined in various diseases. Notably, bempedoic acid, a prodrug activated exclusively in the liver by the enzyme very long-chain acyl-CoA synthetase-1 into its active form, is a first-in-class oral ACLY inhibitor that lowers LDL and hepatic cholesterol production as well as major cardiovascular events [71, 72]. Bempedoic acid has also been reported to improve hepatic lipid metabolism independent of ACLY [73]. The inhibition of ACLY enhances antitumor immunity and suppresses hepatocellular carcinoma [74, 75]. Numerous types of experimental ACLY inhibitors have been developed and are frequently employed in preclinical studies in addition to bempedoic acid. BMS-303141 is a potent small-molecule inhibitor of ACLY, commonly employed to assess ACLY function *in vitro* and *in vivo* [76]. Our findings with BMS-303141 demonstrated a significant reduction of pro-inflammatory cytokines in macrophages, highlighting the critical role of ACLY in inflammation. Unlike downstream inhibitors of fatty acid synthesis, ACLY inhibition uniquely alters the epigenetic landscape, further supporting its role as a central immunometabolic regulator.

In conclusion, our study demonstrates that ACLY exerts a crucial role in macrophage innate immunity by linking cellular metabolism to epigenetic control. We shed light on how metabolic enzymes regulate inflammatory gene programs in cardiovascular disease by identifying the ACLY-KDM6A-H3K9me3 axis that maintains STING-dependent IFN-I response in plaque macrophages. Thus, metabolically controlled epigenetic checkpoints are potential therapeutic targets to limit vascular inflammation. Both KDM6A (GSK-J4) and STING (H-151 and C-176) are already pharmacologically targetable [77–79], positioning this axis as an immediately actionable strategy to reduce plaque vulnerability independent of lipid-lowering approaches.

## Methods

### Experimental animals

All animal work was approved by the University of Pittsburgh IACUC and followed NIH guidelines and was reported in accordance with the ARRIVE guidelines. Mice had free access to food and water and lived on a 12-hour light/dark cycle at about 70°F and 40% humidity. We purchased C57BL/6J wild-type (000664, RRID: IMSR_JAX:000664), *LysM^Cre/Cre^* (004781, RRID: IMSR_JAX:004781), *Acly^fl/fl^* (030772, RRID: IMSR_JAX:030772), *ApoE^-/-^* (002052, RRID: IMSR_JAX:002052), and *Ldlr^-/-^* (002207, RRID: IMSR_JAX:002207) mice from The Jackson Laboratory. We crossed *Acly^fl/fl^* mice with *LysM^Cre/Cre^* animals to generate *LysM^Cre/+^Acly^fl/fl^* mice, which lack *Acly* specifically in myeloid cells. Cre-negative *LysM^+/+^Acly^fl/fl^* littermates were used as controls. All mice were 10-12 weeks old at the start of the experiments. To prevent the variability caused by the estrous cycle and sex hormones in female mice, only male mice were used. This is common in atherosclerosis studies [80, 81]. Only age-matched littermates were compared. For bone marrow chimeras, we lethally irradiated *Ldlr^-/-^* recipients and reconstituted them with donor marrow from either genotype via retro-orbital injection under 2% isoflurane anesthesia. After four weeks of recovery, mice went on an atherogenic diet (21% milk fat, 0.2% cholesterol [0.15% added, 0.05% from milk fat]; Teklad, TD88137) for four months before we collected tissue for plaque analysis and RNA sequencing. Sample size was determined by power analysis (α=0.05, 95% confidence level) based on the expected mean difference and standard deviation from our preliminary data. Mice were randomly assigned to treatment groups. We performed plaque, immunofluorescence, and flow cytometry analyses blinded to genotype and treatment. The following primers were used for genotyping: *Acly^fl/fl^*: Forward-CCCTCAGAAGGTCAGAGAACA and Reverse-CAGCAGGAGAGCTAGGACCA, LysMCre: Mutant-CCCAGAAATGCCAGATTACG, Common-CTTGGGCTGCCAGAATTTCTC, and Wild type TTACAGTCGGCCAGGCTGAC.

### BMDM isolation, culture, and treatments

We flushed bone marrow from the femurs and tibiae of donor mice and cultured it for 6-7 days in DMEM with 20% L929-conditioned medium to generate bone marrow-derived macrophages (BMDMs). BMDMs were then treated with native LDL (nLDL) or oxidized LDL (oxLDL) at 100 μg/mL. For ACLY inhibition experiments, cells were pretreated with BMS-303141 (0, 10, 20, or 40 μM) (Fisher scientific, 46-091-0) before oxLDL stimulation. ACC was inhibited the same way, using a small-molecule ACC inhibitor prior to oxLDL exposure.

### siRNA-mediated gene silencing in vitro

BMDMs were transfected with siRNA targeting *Acly*, *Fasn*, *Acca*, or *Kdm6a*, or with a non-targeting control siRNA, using Lipofectamine RNAiMAX (Thermofisher, 13778-150) according to the manufacturer’s protocol. Cells were maintained in serum-free medium during the transfection period and returned to complete medium for 48-72 hours prior to downstream analysis. Knockdown efficiency for each target was confirmed by qPCR.

### RT-PCR

The RNeasy RNA isolation kit (Qiagen, 74104) was used to extract RNA from BMDMs. Aortic arches from bone marrow chimeric mice treated with *siControl* or *siKdm6a* were preserved in RNAlater immediately upon harvest. Aortic arches were homogenized in Buffer RLT via two sequential passes through a shredder column, with on-column DNase I digestion (Qiagen) before elution using the same kit. RNA was reverse-transcribed into cDNA with a high-capacity kit (Applied Biosystems), and target transcripts were amplified by quantitative RT-PCR with SYBR Green (Applied biosystems, A25742) using primers designed and synthesized by Integrated DNA Technologies (sequences provided in Table S2). β-actin served as the normalization control for all Ct-based expression calculations. Resulting expression data were visualized as heatmaps built in Microsoft Excel (RRID:SCR_016137).

### DOTAP lipidoid nanoparticle-mediated gene silencing *in vivo*

*Ldlr^-/-^* recipients were lethally irradiated and reconstituted via retro-orbital injection with bone marrow from *LysM^+/+^Acly^fl/fl^* or *LysM^Cre/+^Acly^fl/fl^* donors. We then randomized the reconstituted mice to weekly retroorbital injections of either control siRNA (siControl) or *Kdm6a* siRNA (siKdm6a) for the last 8 weeks of the study. Each siRNA was mixed with, DOTAP lipidoid nanoparticle (Encapsula Nanosciences, GEN-7001) at a 1:7.5 weight ratio, brought to a final volume of 100 µl with saline, and incubated on ice for 15-20 minutes before injection at 1.5 mg/kg DOTAP.

De-identified human carotid artery tissue was obtained under an IRB-approved collaboration with Dr. Leers (protocols STUDY19020234, PRO18060512, and STUDY19040357), providing control arteries and advanced plaques from patients undergoing carotid endarterectomy (patient demographics summarized in Supplementary Table 3), as specimens were de-identified, no clinical or demographic information could be linked to individual samples. Informed consent was waived because the specimens were de-identified. Tissue was fixed and processed for OCT embedding (immunofluorescence) and cryosectioned at 10 µm prior to staining.

### Immunofluorescence, confocal microscopy, and western blotting

Aortic root sections from mice were stained with Masson’s Trichrome to assess plaque area, fibrous cap thickness, and necrotic core area, with images acquired using a Precipoint slide scanner. Oil Red O staining was used as an orthogonal measure of lesion lipid content, expressed as a ratio of stained area to total root area. For immunofluorescence, cryosections of mouse aortic root or human carotid artery were permeabilized with 0.1% Triton X-100 in PBS and stained with primary antibodies against ACLY (Invitrogen, PA5-29495; RRID:AB_2546971), F4/80 (Thermofisher, MA1-91124; RRID:AB_2277854) or CD68 (eBioscience, 14-0681-82; RRID:AB_2572857) as macrophage markers, KDM6A (Thermofisher, MA5-27791; RRID:AB_2735252), STING (Thermofisher, MA5-26030; RRID:AB_2725437), pSTING (Thermofisher, PA5-105674; RRID:AB_2817102), and H3K9me3 (Active Motif, 39161; RRID:AB_2532132), followed by appropriate fluorophore-conjugated secondary antibodies; nuclei were counterstained with DAPI. Images were acquired using confocal microscopy and quantified using ImageJ (Fiji, RRID:SCR_002285).

For western blotting, BMDMs were lysed in RIPA buffer containing protease inhibitors, and lysates were resolved by SDS-PAGE, transferred to nitrocellulose membranes, and probed with antibodies against H3K9me3 (Active motif, 39161, RRID:AB_2532132) and β-actin (loading control) (Thermofisher, MA5-15739, RRID:AB_10979409) followed by chemiluminescent detection and band-intensity quantification using ImageJ.

### Bulk RNA sequencing and pathway analysis

Transcriptomic data were processed and analyzed using CLC Genomics Workbench (RRID:SCR_011853). FASTQ files generated by (Health Science Sequencing core at UPMC Children’s Hospital, Pittsburgh) were imported into CLC Genomics Workbench 26 and a quality-control report was generated to evaluate read quality, with a PHRED score below 40 considered acceptable for downstream analysis. Following adapter trimming at the 3′ end, reads were aligned to the *Mus musculus* reference genome (mm10) and gene expression was expressed as reads per kilobase of transcript per million mapped reads (RPKM). Differential gene expression was then calculated between *LysM*^+/+^ *Acly*^fl/fl^ and *LysM^Cre/+^Acly^fl/fl^* aortic macrophages, with genes considered differentially expressed at a threshold of ≥2 log2 fold change and FDR-corrected p < 0.05 (using Benjamini-Hochberg). Genes meeting this cutoff were displayed in a heatmap. Next, differentially expressed genes were analyzed using Ingenuity Pathway Analysis (IPA, RRID: SCR_008653) to detect enriched biological processes and diseases. Upstream transcriptional regulators were predicted based on activation z-score.

### Chromatin immunoprecipitation (ChIP)-qPCR

BMDMs from *LysM*^+/+^ *Acly*^fl/fl^ and *LysM^Cre/+^Acly^fl/fl^* mice, treated with control or Kdm6a siRNA where indicated, were fixed with 1% PFA, quenched with glycine, lysed, and sonicated to shear chromatin. Sheared chromatin was immunoprecipitated overnight at 4°C using Dynabeads (Thermo fisher, 10003D) pre-coupled with an anti-H3K9me3 antibody or rabbit IgG control. Bead-bound complexes were washed, eluted, and DNA was purified by phenol-chloroform extraction and ethanol precipitation from both immunoprecipitated (IP) and input samples. Enrichment of H3K9me3 at the *Sting* promoter was quantified by qPCR using primers designed with NCBI Primer-BLAST, and results were expressed as fold enrichment relative to the IgG control.

### Organ harvesting and flow cytometry

Following euthanasia in accordance with University of Pittsburgh IACUC protocols, mice were perfused transcardially with PBS via the left ventricle prior to tissue harvest. Excised aortas were harvested, minced, and enzymatically digested in 450 U/mL collagenase I (Sigma, C0130), 125 U/mL collagenase XI (Sigma), 60 U/mL DNase I (Worthington), 60 U/mL hyaluronidase (Sigma-Aldrich), and 20 µM HEPES at 37°C with agitation (750 rpm) for 20 minutes; the resulting suspension was passed through a 70 µm strainer and resuspended in FACS buffer (PBS + 0.5% BSA) following centrifugation. Bone marrow was collected by excising the femur, trimming both epiphyses, and flushing the marrow cavity through a cell strainer using a 25-gauge needle; residual marrow was dislodged from the bone with a syringe plunger and rinsed through the strainer with FACS buffer until fully cleared. Blood was obtained by terminal cardiac puncture and subjected to RBC lysis buffer (3 minutes, room temperature) followed by centrifugation and resuspension in FACS buffer. Viable cell counts across all tissues were determined by trypan blue exclusion using a hemocytometer. For staining, cell suspensions were resuspended in FACS buffer and split for leukocyte panels; aliquots were pelleted and resuspended in antibody mixture at a 1:600 dilution (100 µL for leukocyte staining).

The following antibodies were used to identify myeloid and lymphoid populations: CD45.2 (BioLegend, 109820, clone 104, lot B364148; RRID:AB_492872), CD11b (BD Biosciences, 557657, clone M1/70, lot 1271559; RRID:AB_396772), CD115 (Thermofisher 53-1152-82, clone AFS98, lot 2178246; RRID:AB_2016696), Ly6G (Biolegend, 127614, clone 1A8, lot B460107; RRID:AB_2227348), Ly-6C (Biolegend, 128028, clone HK1.4, lot B430820; RRID:AB_10897805), F4/80 (BioLegend, 123114, clone BM8, lot B370041; RRID:AB_893478), CD3 (BD Biosciences, 564008, clone 17A2, lot 2526889; RRID: AB_2732058), and CD19 (BD Biosciences, 563148, clone 1D3, lot 3130912; RRID:AB_2732057). Myeloid cells were identified as CD45.2+CD11b+CD19-; neutrophils as CD45.2+CD11b+CD115-Ly6G+; monocytes as CD45.2+CD11b+CD115+Ly6G-; macrophages as CD45.2+CD11b+CD115+Ly6G−F4/80+; Ly6C-high monocytes as CD45.2+CD11b+CD115+Ly6G-F4/80-Ly6C+.

### ACLY enzymatic activity and cytokine measurement

ACLY enzymatic activity was measured in lysates from nLDL- or oxLDL-stimulated BMDMs using a commercially available colorimetric/fluorometric ACLY activity assay kit, according to the manufacturer’s instructions, and normalized to total protein concentration. Concentrations of IL-1β, IL-6, TNF-α, and MCP-1 in BMDMs culture supernatants were measured by ELISA according to the manufacturers’ protocols.

### Statistical analysis

Data are reported as mean ± SEM throughout the manuscript. Normality of data distribution was assessed using the Shapiro-Wilk test. Two-group comparisons were evaluated with the Mann-Whitney test when data did not follow a normal distribution. For comparisons involving three or more groups, one-way ANOVA followed by Bonferroni-corrected post hoc testing was used. All analyses were carried out in GraphPad Prism (RRID:SCR_002798), with statistical significance defined as *p<0.05.

## Data availability

The article and its online supplementary files contain all the information.

## Acknowledgments

This research was funded by the National Institutes of Health (NIH) grants R01HL142629, R01HL142629-04W1, R01HL143967, R01AG069399 and R01DK129339 awarded to Dr. Dutta. Dr. Kubra received funds from Vascular Medicine NIH Training Grant (2T32HL110849 - 11A1). The Center for Biologic Imaging (CBI), University of Pittsburgh, used NIH-supported grants to perform confocal microscopy; specifically, NIH grant 1S10OD019973-01 funded the confocal microscope. Bulk RNA-seq data analysis was carried out using CLC Genomics Workbench software, licensed through the Molecular Biology Information Service of the Health Sciences Library System (HSLS), University of Pittsburgh. BioRender software was used to create the visual abstract/schematic.

## Author Contributions

KK were involved in designing and executing the experiments, data analysis, and manuscript writing. SV were involved in *LysM^Cre/+^Acly^fl/fl^* mouse generation, executing the experiments and data analysis. AU performed qPCR analysis and assisted with ELISA and histological staining. SG performed mouse genotyping. PD designed the experiments, analyzed data, and secured funding to complete the study.

