## Supplementary Figures 1-2 and Supplementary Tables 1-3 for "ACLY deficiency suppresses type I interferon response by upregulating KDM6A and suppressing STING in atherosclerotic plaque macrophages": Supplementary.docx

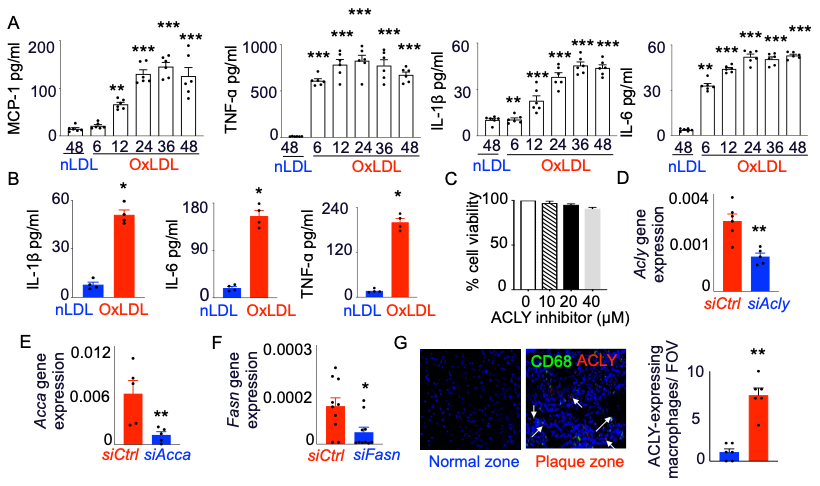
**Supplementary Figure 1: Characterization of ACLY expression and function in mouse and human atherosclerotic plaque macrophages.** (A) Cytokine release (MCP-1, TNF-α, IL-1β, and IL-6) from BMDMs treated with nLDL (48 hours) or oxLDL for the indicated durations (6, 12, 24, 36, and 48 hours) was measured by ELISA. (n=5-7/group, one-way ANOVA with Bonferroni post hoc test). (B) Cytokine release (IL-1β, IL-6, and TNF-α) from BMDMs treated with nLDL or oxLDL for 48 hours is shown. (n=4/group, Mann-Whitney test). (C) Cell viability of BMDMs treated with increasing concentrations of an ACLY inhibitor (0, 10, 20, and 40 µM) is shown, demonstrating no significant loss of viability across doses. (n=5/group, one-way ANOVA with Bonferroni post hoc test). (D-E) *Acly* (D) and *Acca* (E) in oxLDL-stimulated BMDMs transfected with control siRNA or siRNA targeting the respective gene were measured by qPCR. (n=5-7/group, Mann-Whitney test). (F) Fasn expression in BMDMs isolated from chow diet (CD)- or high-fat diet (HFD)-fed mice, transfected with control siRNA or Fasn siRNA is shown. qPCR was performed to confirm the knockdown efficiency (n=10/group, Mann-Whitney test). (G) Representative confocal images of human carotid endarterectomy sections from normal and plaque zones are provided; arrows indicate co-localizing cells. The number of ACLY-expressing macrophages per field of view (FOV) is quantified. n=6, Mann-Whitney test. Data represent mean ± SEM. *p<0.05, **p<0.01, ***p<0.001.

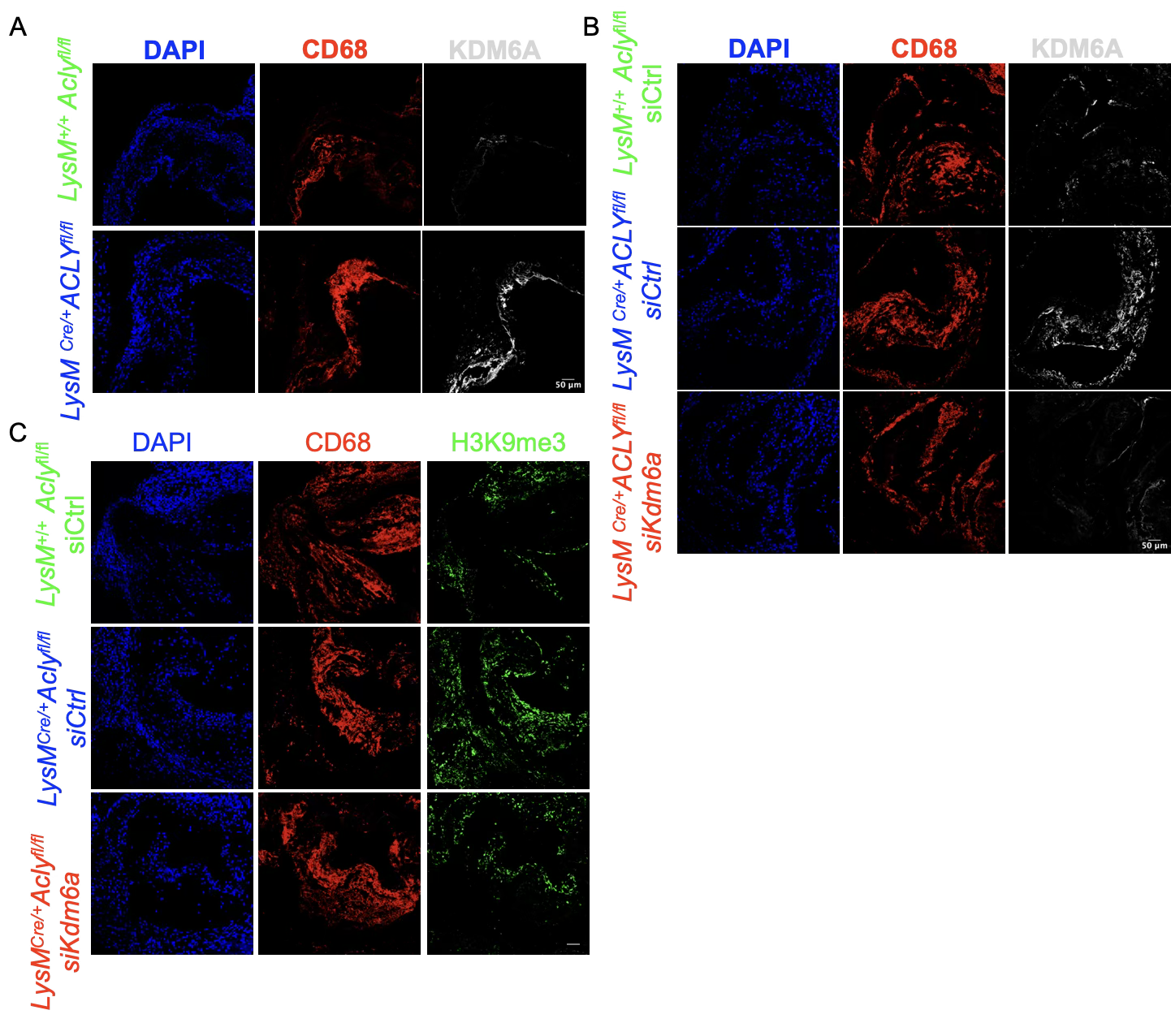
**Supplementary Figure 2: Confocal microscopy of aortic root sections was performed to measure KDM6A and H3K9me3.** A) DAPI, CD68, and KDM6A staining in aortic root sections from *LysM*^+/+^ *Acly*^fl/fl^ and *LysM^Cre/+^Acly^fl/fl^* mice is shown. (B) DAPI, CD68, and KDM6A, and (C) DAPI, CD68, and H3K9me3 staining in *siCtrl* and *siKdm6a*-treated bone marrow chimeric mice is displayed. Scale bar, 50 µm.

| **Upstream Regulator** | **Molecule Type** | **Predicted Activation State** | **Activation z-score** | **p-value of overlap** | **Target Molecules in Dataset** |
| --- | --- | --- | --- | --- | --- |
| Pka | complex | Activated | 2 | 0.00473 | CCK, CYP11A1, STAR, UCP1 |
| KDM6A | enzyme | Activated | 2.236 | 0.000228 | ALB, F2, GC, PAH, TTR |
| LHX1 | transcription regulator | Activated | 2.219 | 0.0541 | ALDOB, ASS1, FBP1, FUT9, PAH |
| LEF1 | transcription regulator | Activated | 2.236 | 0.0422 | AXIN2, CCDC80, CPE, ID2, PTGER2 |
| PPARG | ligand-dependent nuclear receptor | Activated | 3.228 | 0.0000445 | Acaa1b, ACOX1, BACE1, C3, CIDEA, CXCL2, ETS1, FABP1, FGF1, GATA2, GSTA3, HMGCS2, IFNB1, MGST1, PCK1, RBP4, SCD, SERPINA1, UCP1 |
| CEBPA | transcription regulator | Activated | 2.376 | 0.000187 | APOA4, ASS1, BHMT, CPS1, CYP11A1, PCK1, PTGFR, SCD, STAR, TGFB2, UCP1 |
| ACOX1 | enzyme | Activated | 2.63 | 0.0214 | ACOX1, CES3, CPOX, HPD, Nat8f2, PAH, SERPINA1 |
| DICER1 | enzyme | Activated | 2.219 | 0.472 | ACVR1C, AXIN2, PTPRN, TGFB2, UCP1 |
| XBP1 | transcription regulator | Activated | 2.425 | 0.000234 | APOA1, CXCL2, CYP2E1, IFNB1, SERPINA1, TTR |
| LIPE | enzyme | Activated | 2.169 | 0.00195 | ADH1C, ALDH1A1, CDO1, ID2, PCK1, RBP4, SCD, STAR |
| HNF1A | transcription regulator | Activated | 3.672 | 0.0000103 | ADH1C, ALB, ALDOB, AMBP, C5, CDO1, F2, FBP1, GC, PAH, PGK1, SERPINA1, TAT, TTR |
| SMARCB1 | transcription regulator | Activated | 2 | 0.0553 | Cyp2d26, CYP2E1, FBP1, PCK1 |
| TRIM24 | transcription regulator | Activated | 2.393 | 0.00571 | DDX60, EPSTI1, FAM110B, GBP2, IFIT1B, IFNB1, SOCS2 |
| HTT | transcription regulator | Activated | 2 | 0.0148 | APOA1, COL4A1, DCN, KCNQ2, NGEF, PLCB1, RBP4, SERPINA3 |
| Hmgn3 | other | Activated | 2.433 | 5.4E-09 | Acaa1b, AHSG, AMBP, APOA1, APOA2, FGA, KNG1, SERPINA1, TTR |
| Esrra | transcription regulator | Activated | 2.236 | 0.0559 | ACOX1, ALDOB, APOA4, FABP1, FBP1 |
| HOXA10 | transcription regulator | Inhibited | -2.449 | 0.0116 | CA3, CYP2E1, GSTA3, ME1, Meis1, SCD |
| SLC27A2 | transporter | Inhibited | -2.425 | 0.000181 | Acaa1b, ACOX1, ALDH1A1, FABP1, ME1, SCD |
| PML | transcription regulator | Inhibited | -2.364 | 0.000145 | ACOX1, APOA1, CPE, FABP1, ID2, ME1, SCD, UCP1 |
| DIO3 | enzyme | Inhibited | -2.01 | 0.0000387 | ADAMTS5, ALDH1A1, CIDEA, CYP11A1, GLS2, KCNC2, MC4R, NR5A1, PAQR6, PLEKHB1, RBP4, SLC13A2, XYLB |

**Supplementary Table 1: Ingenuity Pathway Analysis (IPA) revealed the upstream regulators in *Acly*-deficient aortic macrophages.** Upstream regulators predicted to be activated or inhibited in *LysM^Cre/+^Acly^fl/fl^* relative to *LysM*^+/+^ *Acly*^fl/fl^ aortic macrophages are listed, based on differential gene expression from RNA-seq.

| **Purpose** | **Target** | **Primer** | **Sequence** |
| --- | --- | --- | --- |
| Genotyping | Aclyfl/fl | Forward | CCCTCAGAAGGTCAGAGAACA |
| Genotyping | Aclyfl/fl | Reverse | CAGCAGGAGAGCTAGGACCA |
| Genotyping | LysMCre | Mutant | CCCAGAAATGCCAGATTACG |
| Genotyping | LysMCre | Common | CTTGGGCTGCCAGAATTTCTC |
| Genotyping | LysMCre | Wild type | TTACAGTCGGCCAGGCTGAC |
| qPCR | *Acly* | Forward | AAG GCG CAT AAC GAT ACC AC |
| qPCR | *Acly* | Reverse | CCG CCT ACT GCG ACT ATA GAG A |
| qPCR | *Fasn* | Forward | GGAGGTGGTGATAGCCGGTAT |
| qPCR | *Fasn* | Reverse | TGGGTAATCCATAGAGCCCAG |
| qPCR | *Acca* | Forward | TCCCCTCCGTCAGCAGCCAATGGG |
| qPCR | *Acca* | Reverse | ATCCCCGGTCCCGCCCTCGGCTCC |
| qPCR | *Kdm6a* | Forward | CGGGCGGACAAAAGAAGAAC |
| qPCR | *Kdm6a* | Reverse | CATAGACTTGCATCAGATCCTCC |
| qPCR | *Sting* | Forward | TTT TCA TCT GCC TTC CAG GT |
| qPCR | *Sting* | Reverse | GCG CAC ACA CAC TAA AAA CTG |
| qPCR | *Ifna1* | Forward | GGA TGT GAC CTT CCT CAG ACT C |
| qPCR | *Ifna1* | Reverse | ACC TTC TCC TGC GGG AAT CCA A |
| qPCR | *Isg15* | Forward | GGTGTCCGTGACTAACTCCAT |
| qPCR | *Isg15* | Reverse | TGGAAAGGGTAAGACCGTCCT |
| qPCR | *Cxcl10* | Forward | CCAAGTGCTGCCGTCATTTTC |
| qPCR | *Cxcl10* | Reverse | GGCTCGCAGGGATGATTTCAA |
| qPCR | *Ifit3* | Forward | GAAGGAACTGGGCCGCCTGCTAAG |
| qPCR | *Ifit3* | Reverse | GCCCTGGCCCATTTCCTCACTACC |
| qPCR | *Il1b* | Forward | TGGACCTTCCAGGATGAGGACA |
| qPCR | *Il1b* | Reverse | GTTCATCTCGGAGCCTGTAGTG |
| qPCR | *Il6* | Forward | TAG TCC TTC CTA CCC CAA TTT CC |
| qPCR | *Il6* | Reverse | TTG GTC CTT AGC CAC TCC TTC |
| qPCR | *Tnf-α* | Forward | CCCTCACACTCAGATCATCTTCT |
| qPCR | *Tnf-α* | Reverse | GCTACGACGTGGGCTACAG |
| qPCR | *Mcp1* | Forward | AAAACACGGGACGAGAAACCC |
| qPCR | *Mcp1* | Reverse | ACGGGAACCTTTATTAACCCCT |
| qPCR | *Nlrp3* | Forward | ATTACCCGCCCGAGAAAGG |
| qPCR | *Nlrp3* | Reverse | TCGCAGCAAAGATCCACACAG |
| qPCR | *β-actin* | Forward | TGTTACCAACTGGGACGACA |
| qPCR | *β-actin* | Reverse | GGGGTGTTGAAGGTCTCAAA |
| ChIP-qPCR | *Sting* primer | Forward | ACCAGCCTCCATAAACCAGG |
| ChIP-qPCR | *Sting* primer | Reverse | ACACCTTCAGTTTGGGGGTT |

### **Supplementary Table 2: Primer sequences used for genotyping, qPCR, and ChIP-qPCR are listed in the table.**

| **Patient #** | **Age** | **Sex** | **Clinical Status** | **Plaque Weight** | **Normal Weight** |
| --- | --- | --- | --- | --- | --- |
| 1 | 72 | Female | Asymptomatic | 54 mg | 230 mg |
| 2 | 64 | Male | Asymptomatic | 350 mg | 170 mg |
| 3 | 74 | Male (White) | Symptomatic | 202 mg | 50 mg |
| 4 | 71 | Male | Asymptomatic | 73 mg | 68 mg |
| 5 | 72 | Male | Asymptomatic | 130 mg | 44 mg |
| 6 | 70 | Male | Asymptomatic | 200 mg | 44 mg |

**Supplementary Table 3: Patient demographics.** Healthy carotid arteries and plaques were collected from the same patients who underwent carotid endarterectomy. The tissue specimens were used for ACLY and CD68 immunofluorescence staining.
